# High GD2-Expressing Pediatric Tumor Subtypes and Their Surrogate Markers Identified Through Multi-Assay Ganglioside Analysis

**DOI:** 10.64898/2026.12.02.770773

**Authors:** Claudia Paret, Arthur Wingerter, Arsenij Ustjanzew, Khalifa El Malki, Federico Marini, Alexandra Russo, Desuki Alexander, Katharina Best, Xenia Mohr, Stella Kumpf, Saskia Wagner, Larissa Seidmann, Roger Sandhoff, Jörg Faber

## Abstract

GD2 is a key therapeutic target with heterogeneous expression due to its role as a ganglioside biosynthetic intermediate. We analyzed gangliosides in 40 pediatric tumor specimens by mass spectrometry (MS) and, where feasible, GD2 flow cytometry. We evaluated ganglioside-synthesizing enzyme expression via qRT-PCR alongside transcriptomic data from pediatric cohorts. Central nervous system (CNS) tumors predominantly expressed complex gangliosides, although subsets exhibited elevated GD2, associated with high *B4GALNT1* (which synthesizes GD2 from GD3) and low *B3GALT4* (which converts GD2 into complex gangliosides) expression. Conversely, ganglioside synthesis in Ewing sarcoma, osteosarcoma (OS), and Wilms tumor generally arrested at the simpler precursors GM3/GD3, resulting in limited progression to GD2. However, an OS subset showed elevated GD2 by flow cytometry alongside high *B4GALNT1* expression. Across two RNA-seq cohorts, GD2 scores (Ustjanzew et al., 2025) were high in neuroblastoma, low in Ewing sarcoma and Wilms tumors, and variable in OS. Among four matched RNA-seq/MS specimens, an anaplastic astrocytoma showed the highest GD2 score and abundance. Collectively, these findings reveal distinct, tumor-specific ganglioside synthesis patterns and support GD2 as a promising therapeutic target in subsets of OS and CNS tumors, underscoring the need for patient stratification combining bulk and single-cell GD2 measurements prior to anti-GD2 therapy.

## 1. Introduction

Gangliosides (GG) are sialic acid–containing glycosphingolipids located in cell membranes, where they contribute to cell signaling, recognition, and tissue-specific functions [1]. Altered GG expression has been described in many cancers, including melanoma, neuroblastoma (NB), glioblastoma (GBM), and breast cancer [2]. These observations suggest that dysregulated GG biosynthesis is a common feature of cancer progression. Accordingly, GG such as GD3, GD2, GM2, and GM3 have been investigated as cancer-associated therapeutic targets [3].

Among these GG, GD2 is considered a particularly promising therapeutic target in several tumor entities. Anti-GD2 antibodies, including dinutuximab, dinutuximab beta, and naxitamab, are already standard components of therapy protocols for high-risk NB. Additionally, CAR-T cells and antibody-drug conjugates (ADCs) targeting GD2 are currently undergoing clinical trials across various tumor entities [4], although GD2 expression across cancer types remains incompletely defined. This is partly due to variability in detection methods. Reliable assessment of GD2 is indeed complicated by its lipid nature, which limits the applicability of standard formalin-fixed, paraffin-embedded (FFPE)-based staining approaches. GD2 expression has been reported in pediatric tumors with high unmet medical need, including Ewing sarcoma (EWS), osteosarcoma (OS), and brain tumors [5]. Given the increasing number of clinical studies evaluating GD2-targeted therapies, systematic assessment of GD2 expression across tumor entities may help identify patient populations most likely to benefit from these approaches.

Here, we analyzed the expression of GD2 and other GG by mass spectrometry (MS) in 40 samples from several tumor entities, using NB as a comparator entity known for high GD2 expression. Where feasible, we also assessed cell-surface GD2 by flow cytometry. Our results confirm heterogeneous GD2 expression both across and within tumor entities, with particularly high levels observed in a subset of brain tumors and OS. As GD2 is an intermediate product in the synthesis of more complex GG, we examined its precursors and downstream products to understand at which point the synthesis of GG is arrested (Figure 1). To investigate whether differences across tumor entities were reflected at the transcriptional level, we analyzed the expression of *ST8SIA1*, *B4GALNT1*, and *B3GALT4* and applied the transcriptome-based GD2 score previously published by Ustjanzew et al. [6] in two pediatric pan-cancer RNA-seq cohorts. In an exploratory analysis, we compared the score with MS-measured GD2 abundance in four tumor samples with paired RNA-seq and MS data.

**Figure 1.**
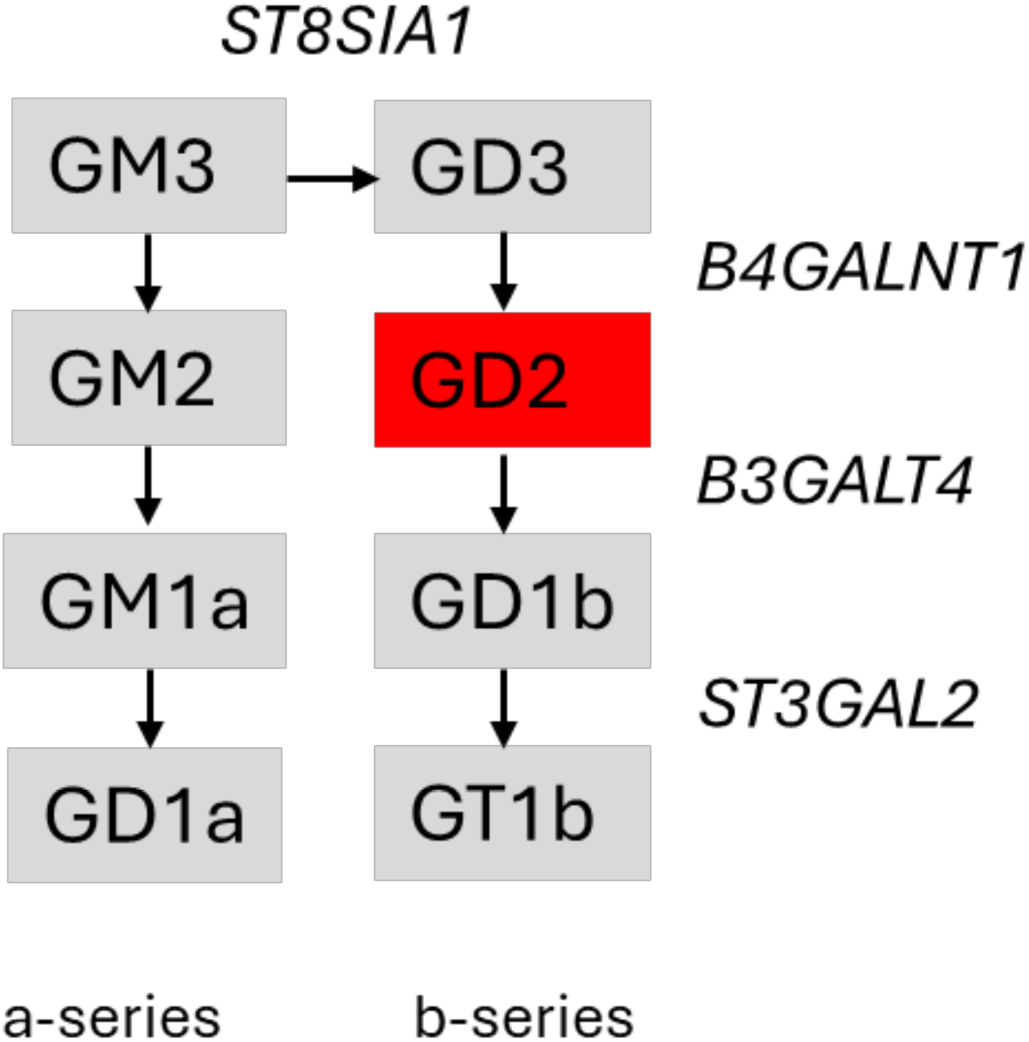
Schematic representation of the synthesis of the a- and the b-series of GG. The biosynthesis of GD2 proceeds via a stepwise enzymatic cascade. Initially, GM3 is converted into GD3 through the action of GD3 synthase, an enzyme encoded by the *ST8SIA1* gene, that catalyzes the transfer of a second sialic acid to the first sialic acid of GM3. Subsequently, GD3 serves as the substrate for GM2/GD2 synthase (encoded by *B4GALNT1*), which catalyzes the addition of an N-acetylgalactosamine residue to yield GD2 from GD3 (and GM2 from GM3). Finally, GD2 undergoes further elongation into GD1b via the transfer of a galactose moiety, a reaction mediated by the β-1,3-galactosyltransferase encoded by the *B3GALT4* gene that also converts GM2 into GM1a.

Our findings support the rationale for including pediatric patients with GD2-expressing tumors in studies of GD2-targeted therapies and may help refine patient selection for GD2-directed treatment strategies.

## 2. Materials and Methods

### 2.1. Liquid chromatography-coupled tandem mass spectrometry and thin-layer chromatography

Shortly, freeze-dried tissues were powdered, and up to circa 20 mg dry weight was extracted three times with chloroform–methanol–water, and lipid extracts were desalted on C18 columns, separated into neutral and acidic lipids via DEAE ion exchange. An aliquot of the acidic lipid extract corresponding to 600 µg sample protein was mixed with isotopically labeled gangliosides (Avanti Polar Lipids, Alabaster, AB, USA) and measured using an Acquity I class UPLC (Waters, Milford, MA, USA) equipped with an ACQUITY UPLC Glycan BEH Amide column (1.7 µm beads with 130 Å, 150 mm × 2.1 mm, Waters, Milford, MA, USA). Eluting gangliosides were detected with a triple-quadrupole-like tandem mass spectrometer (Xevo TQ-S, Waters, Milford, MA, USA). Upon collision induced dissociation, transitions of the deprotonated ganglioside molecules to sialic acid fragments in the negative electrospray multiple reaction monitoring mode were used for quantification in relation to the corresponding isotopically labeled ganglioside standards and additional qualifier transitions were used on top of retention time to further discriminate structural isomeric gangliosides. The method has been described in detail in [43].

For thin layer chromatography, a lipid-aliquot corresponding to 300 µg protein was sprayed onto a HPTLC Silica gel 60 F_254_ plate (Merck, Darmstadt, Germany) with a Linomat IV (Camag, Muttenz, Switzerland) and developed with a pre-run solvent (chloroform–acetone, 1:1), dried, then run in chloroform–methanol–0.2% aqueous CaCl2 (45:45:10) as described in detail in [7] Detection of ganglioside GD2 was performed using the immuno-overlay technique using an anti-GD2 antibody (BD Pharmingen, San Diego, CA, USA #554272, clone 14.G2a), followed by alkaline phosphatase-conjugated secondary antibody and BCIP/NBT substrate (SigmaFAST, Sigma-Aldrich, Taufkirchen, Germany). In order to visualize all GGs, TLC plates were destained in acetone afterwards. Subsequent to drying, plates were sprayed with orcinol reagent using a Derivatizer from Camag (Muttenz, Switzerland), and developed at 120 ◦C as described in detail in [7].

### 2.2. Flow cytometry

The tissue was mechanically minced and enzymatically digested using Liberase (Roche Diagnostics GmbH, Mannheim, Germany) at a final concentration of 5000 µg/ml and 240 units of DNase (Sigma-Aldrich, St. Louis, USA). 350,000 cells were incubated with fluorochrome-conjugated antibodies against CD45 and GD2, or with isotype controls (all BD Biosciences, Heidelberg, Germany). 7-AAD (Immunotech SAS, Marseille, France) was added as a viability marker. Samples were acquired on a BD FACSLyric flow cytometer (BD Biosciences, Heidelberg, Germany) and analyzed using FlowJo software, v10.8.0 (FlowJo LLC, Ashland, USA). Debris was excluded by forward/side scatter, and dead cells were excluded based on 7-AAD uptake. Viable CD45-negative cells served as the reference population to determine the GD2 content. GD2 staining was quantified as the percentage of positive cells and the median fluorescence intensity (MFI) of the positive population

### 2.3. RNA sequencing of the local cohort

Seven samples from the local cohort were additionally subjected to RNA sequencing, comprising four tumor samples (#10.1, #10.2, #12, and #13) and three normal tissue samples: #N-1 (adult frontal lobe), #N-2 (adult parietal lobe), all from Biocat, Heidelberg, Germany and #N-3 (Hippocampus from a 24 months old boy). Libraries were constructed using the TruSeq mRNA stranded protocol (Illumina) using 2 µg total RNA. Paired-end sequencing (150 nt) was performed on a NextSeq500 Instrument (Illumina). Approximately 50 million reads per library were produced.

### 2.4. RNA-seq processing of the local cohort

Quality control on the sequencing data was performed with the FastQC tool (v0.11.2, https://www.bioinformatics.babraham.ac.uk/projects/fastqc/). RNA sequencing reads were aligned to the ENSEMBL Homo_sapiens. GRCh38 primary assembly reference genome. The corresponding annotation ENSEMBL v79 was also retrieved from ENSEMBL FTP website. The STAR aligner (v2.4.0j) was used to perform mapping to the reference genome [44]. Alignments were processed with the featureCounts function of the Rsubread package (v1.28.0, [45]) using the annotation file also used for supporting the alignment.

The count matrix was provided to the framework of DESeq2 (v1.18.0) [46], and subsequently used for estimating GD2 expression levels as described in details below.

### 2.5. Public RNA-seq cohorts

Two publicly available pan-cancer RNA-seq datasets were analyzed: pediatric tumor RNA-seq data from the St. Jude Cloud and the E-MTAB-14038 cohort. For both datasets, diagnostic annotations were harmonized to a common set of tumor entities used throughout the manuscript, and samples without an assignment to one of these entities were excluded. The St. Jude categories Osteosarcoma, Chondroblastic Osteosarcoma, and Osteoblastic Osteosarcoma were combined into the common entity “Osteosarcoma”. Similarly, Wilms and Wilms, Bilateral were combined as “Wilms tumor”. Two molecularly confirmed CNS tumors with BCOR internal tandem duplication were additionally classified as CNS BCOR-ITD based on PeCan annotations. For the St. Jude Cloud cohort, samples originated from the Pediatric Cancer Genome Project (PCGP), Genomes 4 Kids (G4K), Real-Time Clinical Genomics (RTCG), and Childhood Solid Tumor Network (CSTN) datasets. The final St. Jude Cloud cohort comprised 284 samples (Table 2).

**Table 1.** Overview of samples and patients analyzed.

| **Tumors** | **Samples (n=40)** | **Patients (n=34)** |
|---|---|---|
| **CNS-tumors** |  |  |
| Pilocytic astrocytoma | 9 | 9 |
| HGNET-BCOR | 2 | 1 |
| Pleomorphic xanthoastrocytoma | 1 | 1 |
| Anaplastic astrocytoma | 1 | 1 |
| Glioblastoma | 3 | 3 |
| **Extracranial tumors** |  |  |
| Ewing sarcoma | 4 | 2 |
| Osteosarcoma | 8 | 6 |
| Wilms tumor | 8 | 7 |
| Neuroblastoma | 4 | 4 |

**Table 2.** Tumor entities included from the St. Jude Cloud RNA-seq cohort.

| **Tumor entity** | **Number of samples** |
|---|---|
| Neuroblastoma (NB) | 87 |
| Pilocytic astrocytoma (PA) | 8 |
| CNS BCOR-ITD (BCOR-ITD) | 2 |
| Pleomorphic xanthoastrocytoma (PXA) | 4 |
| Anaplastic astrocytoma (AA) | 2 |
| Glioblastoma (GBM) | 4 |
| Osteosarcoma (OS) | 72 |
| Ewing sarcoma (EWS) | 31 |
| Wilms tumor (WT) | 74 |

The E-MTAB-14038 dataset [[47]; ArrayExpress accession E-MTAB-14038] was obtained as a gene-level count matrix from the R2: Genomics Analysis and Visualization Platform. For E-MTAB-14038, harmonization of Neuroblastoma required a combination of the two metadata variables “disease” and “disease_sub_class”. Samples with disease equal to "peripheral_neuroblastic_tumor" were assigned to neuroblastoma only when “disease_sub_class” was either “neuroblastoma” or “pretreated_necrotic_poorly_differentiated_neuroblastoma”. For pleomorphic xanthoastrocytoma, a two-level criterion was applied to avoid including other xanthoastrocytoma diagnoses: disease had to equal xanthoastrocytoma and disease_sub_class had to equal the source annotation pleiomorphic_xanthoastrocytoma. Disease status was additionally categorized as primary disease, metastasis, or recurrence where available. The final E-MTAB-14038 cohort comprised 327 samples (Table 3).

**Table 3.** Tumor entities included from the E-MTAB-14038 RNA-seq cohort.

| **Tumor entity** | **Number of samples** |
|---|---|
| Neuroblastoma (NB) | 71 |
| Pilocytic astrocytoma (PA) | 107 |
| Pleomorphic xanthoastrocytoma (PXA) | 8 |
| Osteosarcoma (OS) | 44 |
| Ewing sarcoma (EWS) | 37 |
| Wilms tumor (WT) | 60 |

### 2.6. RNA-seq preprocessing and batch correction

For both cohorts, genes with fewer than 10 total counts across the respective analysis cohort were excluded prior to further processing. Technical variation was assessed by principal component analysis (PCA) of variance-stabilized count data using the 1,000 most variable genes. A dataset-associated batch effect was observed within the St. Jude Cloud cohort. As dataset, sequencing platform, and library selection protocol were partly collinear, dataset was used as the operational batch variable. Prior to batch correction, we confirmed that dataset and tumor entity were not completely confounded. Batch correction was subsequently performed on the integer count matrix using ComBat-seq implemented in the sva package (v3.58.0), specifying dataset as the batch variable and tumor entity as the biological group to be preserved. Size factors were re-estimated on the batch-corrected count matrix. No relevant batch effect was observed for the E-MTAB-14038 cohort. Therefore, no batch correction was applied.

### 2.7. Gene expression analysis and calculation of the GD2 score

Expression of the ganglioside metabolism genes *B4GALNT1*, *B3GALT4*, and *ST8SIA1* was analyzed in both pan-cancer cohorts and in the seven samples of the local RNA-seq cohort. For the St. Jude Cloud cohort, ComBat-seq-corrected counts were normalized using DESeq2 size factors. For E-MTAB-14038 and the local cohort, DESeq2 size-factor normalization was performed on the uncorrected count matrix.

Reaction Activity Scores (RAS) and predicted GD2 scores were calculated using the GD2Viz R package (v0.01.2) according to Ustjanzew et al. (2025) [6]. Briefly, unnormalized count data were used to calculate reaction activities within the glycosphingolipid metabolic network and to integrate these with pathway topology. The transition-probability-adjusted RAS model was used for calculation and visualization of the predicted GD2 score. For the St. Jude Cloud cohort, the ComBat-seq-corrected count data were used for GD2 score calculation. For the local cohort, predicted GD2 scores were additionally compared with experimentally measured GD2 abundance obtained by mass spectrometry.

### 2.8. qRT-PCR

Total RNA was isolated from fresh-frozen tumor samples using the RNeasy Lipid Tissue Kit (QIAGEN, Hilden, Germany). RNA quality was verified on an Agilent Bioanalyzer (Agilent Technologies, Santa Clara, CA, USA). High-quality RNA was reverse-transcribed into cDNA via the PrimeScript™ RT Reagent Kit with gDNA Eraser (TaKaRa BIO INC, Kusatsu, Japan). Quantitative RT-PCR was then executed on a LightCycler 480 system (Roche, Basel, Switzerland) employing PerfeCTa® SYBR® Green Fast Mix® (Quantabio, Beverly, CA, USA). Target gene expression was calculated using the 2−ΔΔCt method, normalized against the internal control HPRT1. The calibrator was defined as the maximal PCR cycle number minus the average Ct value of *HPRT1*. The specific primer sequences were: *B4GALNT1* forward 5′-CCTTCAGGCAGCTTCTGGT-3′ and reverse 5′-TGCTGTGTTGGTCTGGTAGC-3′; *B3GALT4* forward 5’-GGACTCCTACCGCAACCTC and reverse 5’-CTGATACCAGTTCAGGGACGT; *ST8SIA1* forward 5’-AGTGACAGCTAATCCCAGCA and reverse: TGGCTCTGTTCCTGTCTTCA; *HPRT1* forward 5′-TGACACTGGCAAAACAATGCA-3′ and reverse 5′-GGTCCTTTTCACCAGCAAGCT-3′.

### 2.9. Statistical analysis

Statistical plotting and visualization were completed in GraphPad Prism (v7.02, Boston, MA, USA). Statistical significance between the two independent groups was assessed using the non-parametric Mann-Whitney U test. Two-tailed p-values of less than 0.05 were considered statistically significant. To evaluate the linear relationship between continuous variables, a Pearson’s correlation coefficient (r) was calculated. The statistical significance of the correlation was determined using a two-tailed Student’s t-test with a significance threshold set at 0.05. RNA-seq data processing and analysis were performed in R (v4.5.3) using DESeq2 (v1.50.2), sva (v3.58.0), GD2Viz (v0.01.2), and ggplot2 (v4.0.3). PCA of the pan-cancer datasets was performed by the R package PCA explorer (v3.4.0) on variance-stabilized count data [48]. Gene-expression levels and predicted GD2 scores were analyzed descriptively and displayed together with individual sample values.

## 3. Results

### 3.1. Patient and tumor samples

We analyzed 40 samples from 34 patients, comprising 16 CNS tumor samples and 24 extracranial tumor samples (Table 1 and Supplemental Table 1). The median age at sample collection was 10 years (range: 0–45 years), and the female-to-male distribution was 57.5% to 42.5%. To increase the number of samples in the glioblastoma cohort two adult patients (24 and 45-year-old respectively) were included. Most tumor samples were obtained at primary diagnosis (75.0%), while 25% were collected at relapse. In five patients, serial tumor samples from different stages of the disease course (initial diagnosis, resection after chemotherapy, and/or relapse) were available, allowing descriptive intra-patient comparisons over time.

### 3.2. Extracranial tumors preferentially express the simple gangliosides GM3 and GD3

Using MS, we were able to show that in OS, EWS, and WT samples the GG biosynthesis pathway was restricted at the level of simpler GG GM3 and GD3, suggesting limited conversion toward more complex downstream GG such as GD2 (Figure 1 and Figure 2). GD2 expression was indeed low across the three entities. In OS, GD2 was detectable in all lung metastases analyzed (n=3). Consistent with this interpretation, GM2 expression was also very low, with the exception of one sample in the WT group. This sample, highlighted in red, also showed high expression of GD1a, suggesting that GG synthesis may preferentially proceed through the a-series rather than the b-series pathway. Notably, this thoracic soft tissue metastasis (sample #27.2) differed from the corresponding primary kidney tumor (green dot), which had a GG profile similar to the other Wilms Tumor (WT) of the series (sample #27.1). Thin-layer chromatography (TLC) analysis of the same OS samples provided complementary evidence for their generally low GG abundance (Supplementary Figure 1). OS samples contained low amounts of GG, with GM3 being clearly detectable in only some samples. Moreover, whereas GD2 is visible in NB samples by orcinol staining [7], GD2 could only be detected in OS samples when an anti-GD2 antibody was used for detection. This is consistent with the higher sensitivity of MS compared with TLC-based methods, which likely explains why GD2 was not detectable in all OS samples by TLC.

**Figure 2.**
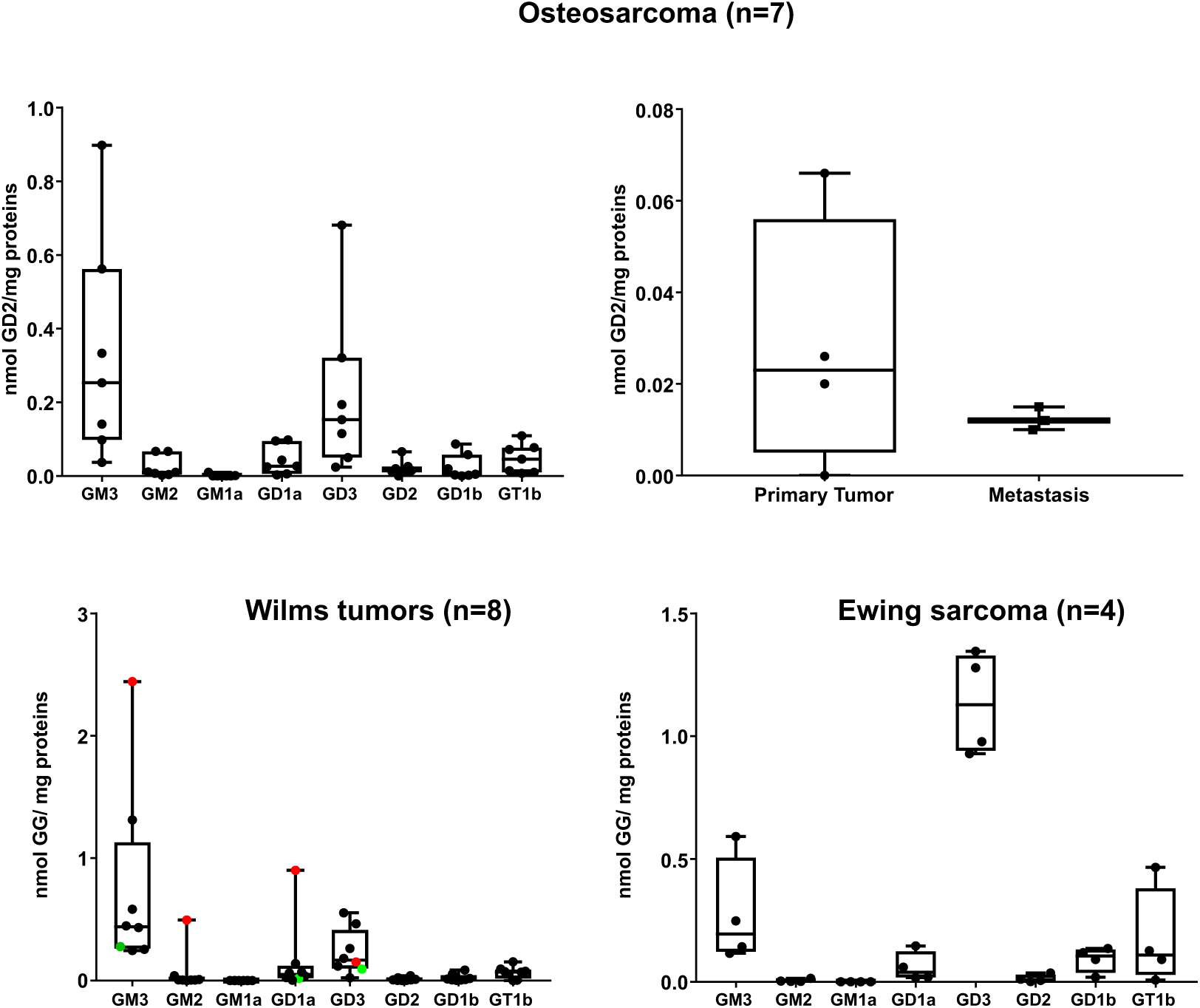
Non-CNS tumors preferentially express simple GG GM3 and GD3. GG of the a-series, including GM3, GM2, GM1a, and GD1a, and of the b-series, including GD3, GD2, GD1b, and GT1b, were analyzed by MS in the indicated tumor samples. Within the osteosarcoma cohort, GD2 expression is shown separately for primary tumors and lung metastases. The samples in green and red in the Wilms tumors group belong to the same patient.

### 3.3. Brain tumor subtypes preferentially express the b-series of gangliosides

Brain tumors showed a heterogeneous GG expression pattern (Figure 3). While GT1b was generally detected across all samples, reaching particularly high levels in pilocytic astrocytoma (PA) and CNS-HGNET-BCOR, GM3 was poorly expressed across these entities. High-grade astrocytic tumors showed marked heterogeneity, particularly with respect to GD2 and GD3 expression. The highest GD2 levels were observed in an anaplastic astrocytoma (AA). Notably, the pleomorphic xanthoastrocytoma (PXA) sample with high GD3 expression showed low GD2 expression. This inverse profile suggests that GD3 accumulation does not necessarily translate into increased GD2 production and may reflect differences in downstream GG biosynthesis among individual tumors.

**Figure 3.**
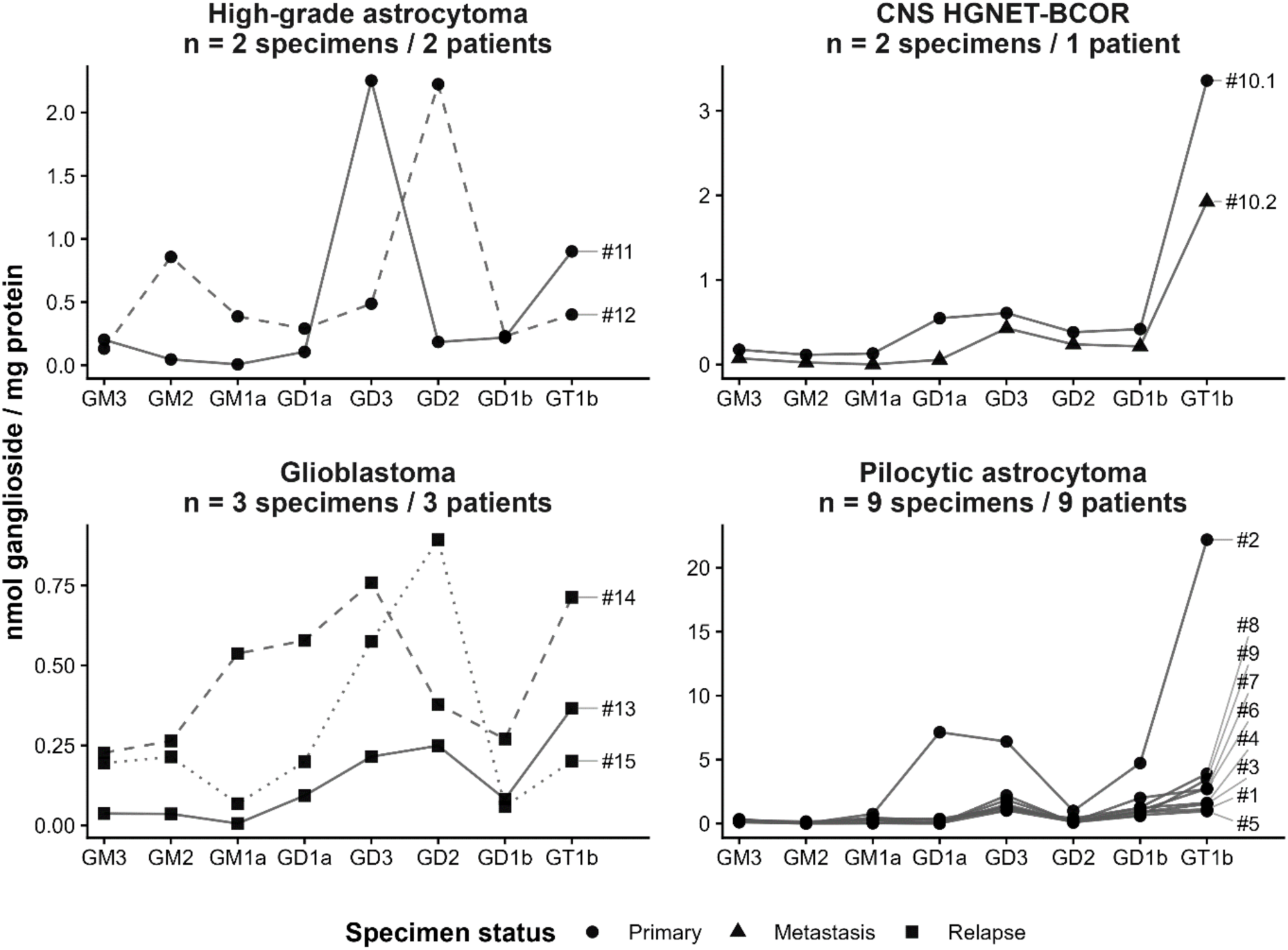
Brain tumors subtypes preferentially express the b-series of GG. GG were analyzed by mass spectrometry in the indicated tumor entities. Each line represents a specimen. The ID of the specimen (indicated with a #) corresponds to the ID of Supplemental Table 1. In the high-grade astrocytoma cohort, #11 is a Pleomorphic xanthoastrocytoma sample and #12 an anaplastic astrocytoma.

GBM samples also displayed substantial heterogeneity and the lowest expression in GT1b. One sample with a very high GD2 concentration (#15) showed the lowest GT1b level, suggesting that GG biosynthesis did not proceed toward more complex GG in this tumor. CNS HGNET-BCOR showed particularly high GT1b expression, and GD2 expression was similar in paired samples obtained from the same patient at diagnosis and at metastasis.

PA predominantly expressed b-series GG, including GD3, GD1b, and GT1b, with especially high levels of the complex GG GT1b. GD2 was also detected at high concentrations in several samples (see also figure 4).

**Figure 4.**
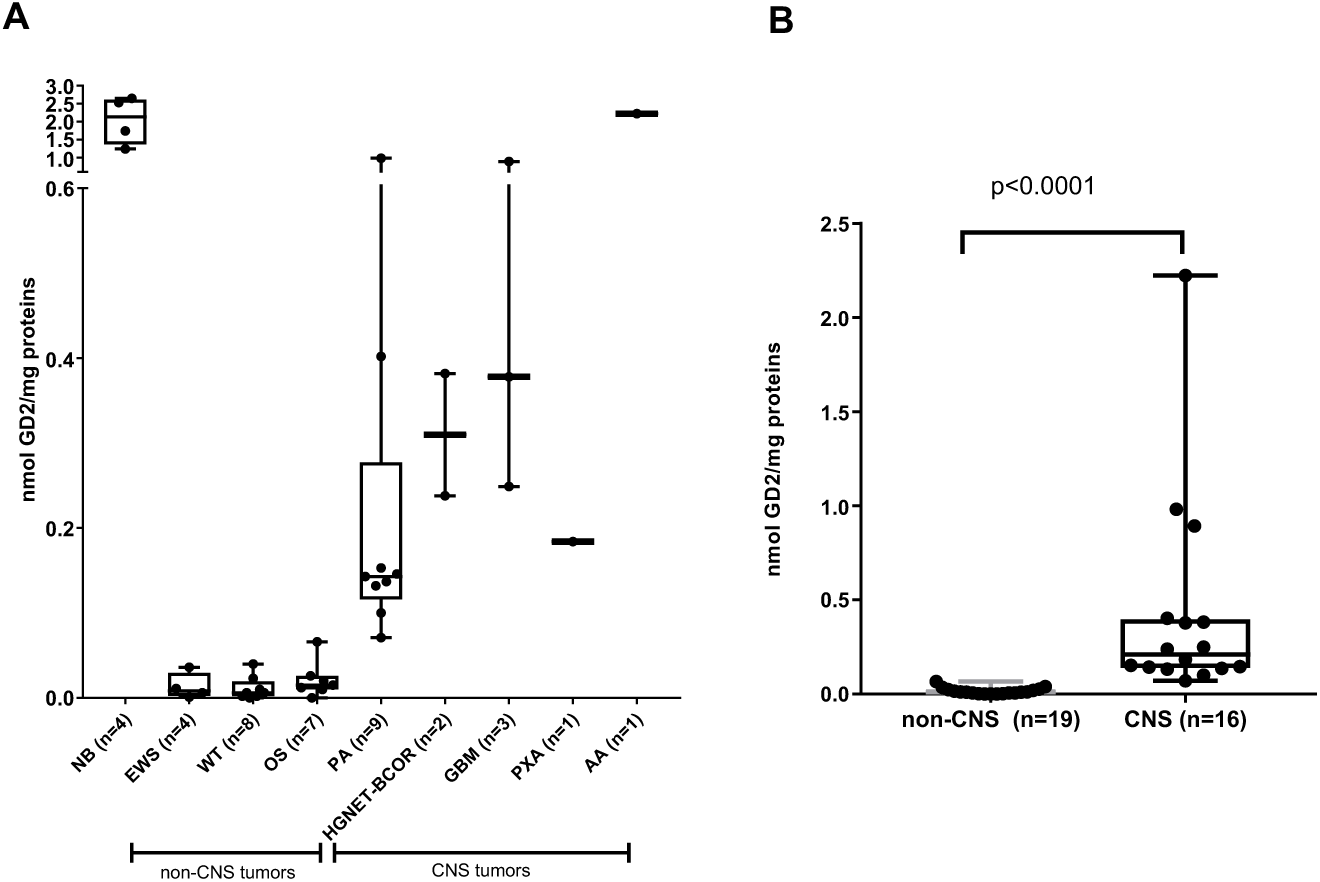
GD2 expression is associated with neuronal differentiation. GD2 was analyzed by Mass Spectrometry. (A) Amount of GD2 across tumor entities. (B) Comparison of GD2 amount between non-CNS and CNS tumors. Statistical significance was assessed using Mann-Whitney U test. NB, neuroblastoma; PA, pilocytic astrocytoma; BCOR-ITD, CNS tumor with BCOR internal tandem duplication; PXA, pleomorphic xanthoastrocytoma; AA, anaplastic astrocytoma; GBM, glioblastoma; OS, osteosarcoma; EWS, Ewing sarcoma; WT, Wilms tumor.

### 3.4. GD2 expression is associated with the neuroectodermal lineage

We compared GD2 expression across the analyzed tumor entities with the levels observed in NB (Figure 4A). Similarly high GD2 concentrations were detected only in CNS tumors. The amount of GD2 in CNS tumors was significantly higher than in non-CNS tumors (p-value < 0.0001, Figure 4B). This finding may reflect the close relationship between GD2 expression and neuronal or neuroectodermal differentiation.

### 3.5. The expression of GD2 is highly heterogeneous within OS

To determine whether low GD2 expression detected by MS reflected heterogeneity in GD2 expression, we analyzed the same samples, whenever possible, by flow cytometry. We then correlated the GD2 levels quantified by MS with the mean fluorescence intensity (MFI) and the percentage of GD2 positive cells. GD2 levels measured by MS positively correlated with the MFI (Figure 5A, r= 0.7266, 95% CI 0.1207 to 0.9381, p=0.0266), but not with the percentage of GD2-positive cells (Figure 5B, r= -0.1619, 95% CI -0.5627 to 0.7458, p=0.6773). Indeed, GD2 MFI and the proportion of GD2-positive cells showed a positive but statistically non-significant association (Figure 5C, r= 0.6154, 95% CI -0.0232 to 0.8973, p=0.05824), indicating high variation within individual samples, with some samples showing a low percentage of GD2-positive cells despite high expression intensity among the positive cells). As expected, high GD2 MFI levels were found particularly in brain tumors and NB. However, some OS samples also exhibited high GD2 MFI, that was not entirely captured by MS (samples #17 and #18.2 in Figure 5A). These samples had a high infiltration of immune cells (Figure 5A and Figure 5D). Since MS is performed on bulk tumor tissue, a high proportion of non-tumor cells inevitably dilutes the tumor-derived GD2 signal, which may explain the discrepancy between the MS analysis and the flow cytometry findings. Of interest, two OS samples had a very high GD2 MFI and high percentage of GD2 positive cells (sample #17 and #21, Figure 5C and Figure 5D). Both samples were isolated from the primary tumor, but GD2 expression was also observed in an OS lung metastasis (#18.2).

**Figure 5.**
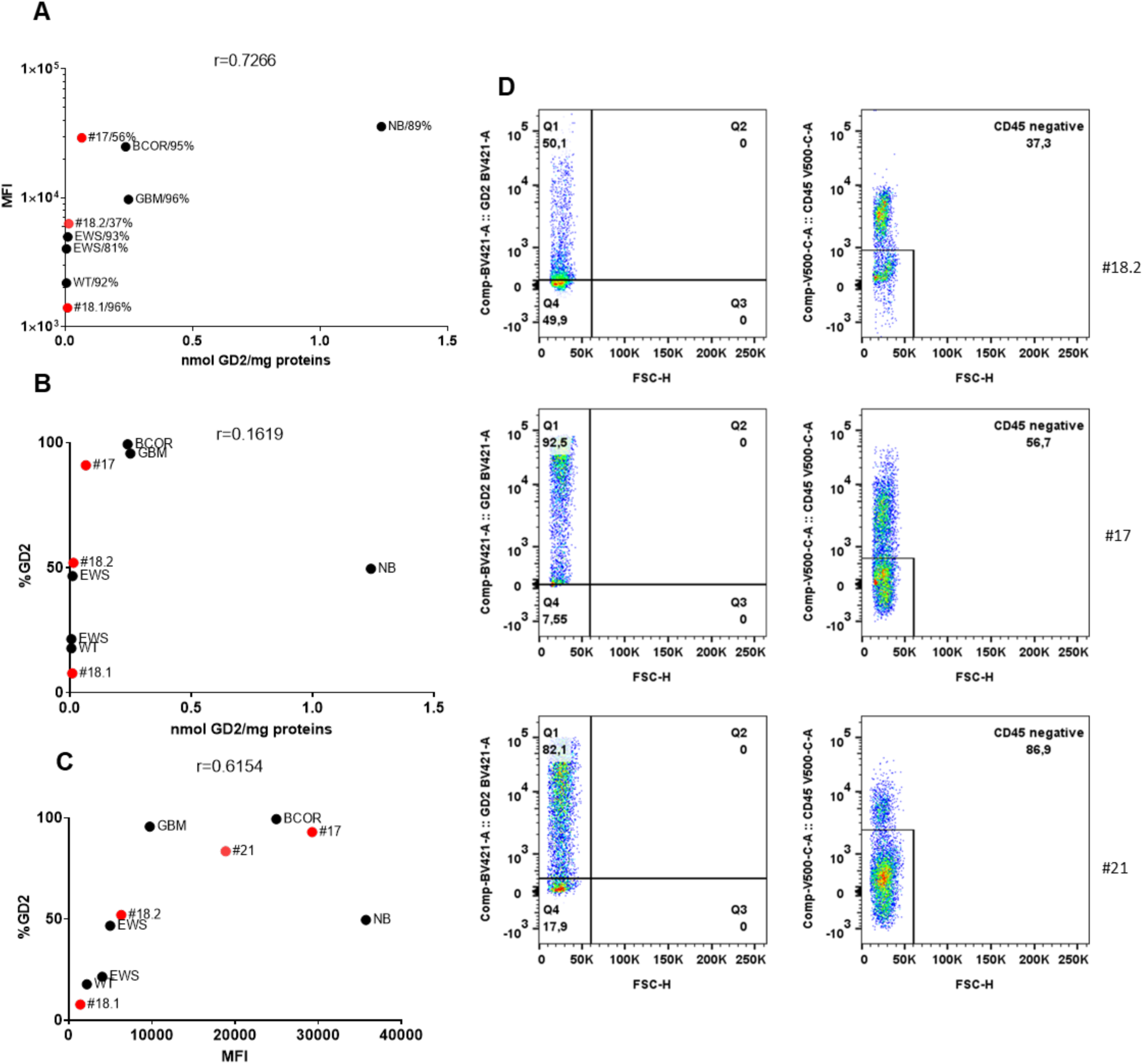
The expression of GD2 is highly heterogeneous within OS. GD2 expression was assessed by mass spectrometry (MS) and flow cytometry. (A) Association between the GD2 mean fluorescence intensity (MFI) measured by flow cytometry and the GD2 abundance measured by MS. The correlation was assessed by Pearson correlation, with the correlation coefficient (**r**) shown in the graph. The tumor entities (GBM: glioblastoma; EWS: Ewing sarcoma; WT: Wilms tumor; NB: neuroblastoma; BCOR: CNS HGNET-BCOR) and the percentage of CD45-negative cells in each sample are indicated. Osteosarcoma (OS) samples are indicated with red dots and with the respective patient ID from Supplemental Table 1. (B) Correlation between the percentage of GD2-positive cells determined by flow cytometry and the amount of GD2 detected by MS. (C) Correlation between GD2 MFI and the percentage of GD2-positive cells measured by flow cytometry. (D) Representative flow cytometry plots of OS samples. The distribution of GD2-positive cells and the proportions of CD45-positive and CD45-negative cells are shown.

### 3.6. Transcriptome-based prediction of GD2 expression

To investigate whether the differences in GD2 abundance observed across tumor entities were reflected at the transcriptional level, we analyzed the expression of three key genes involved in GD2 biosynthesis and downstream metabolism, *B4GALNT1*, *ST8SIA1*, and *B3GALT4*, in two independent pediatric pan-cancer RNA-seq cohorts and in seven samples (four tumor samples (#10.1, #10.2, #12, and #13) and three normal tissue samples (#N-1, #N-2, and #N-3)) from our local cohort (Figure 6).

**Figure 6.**
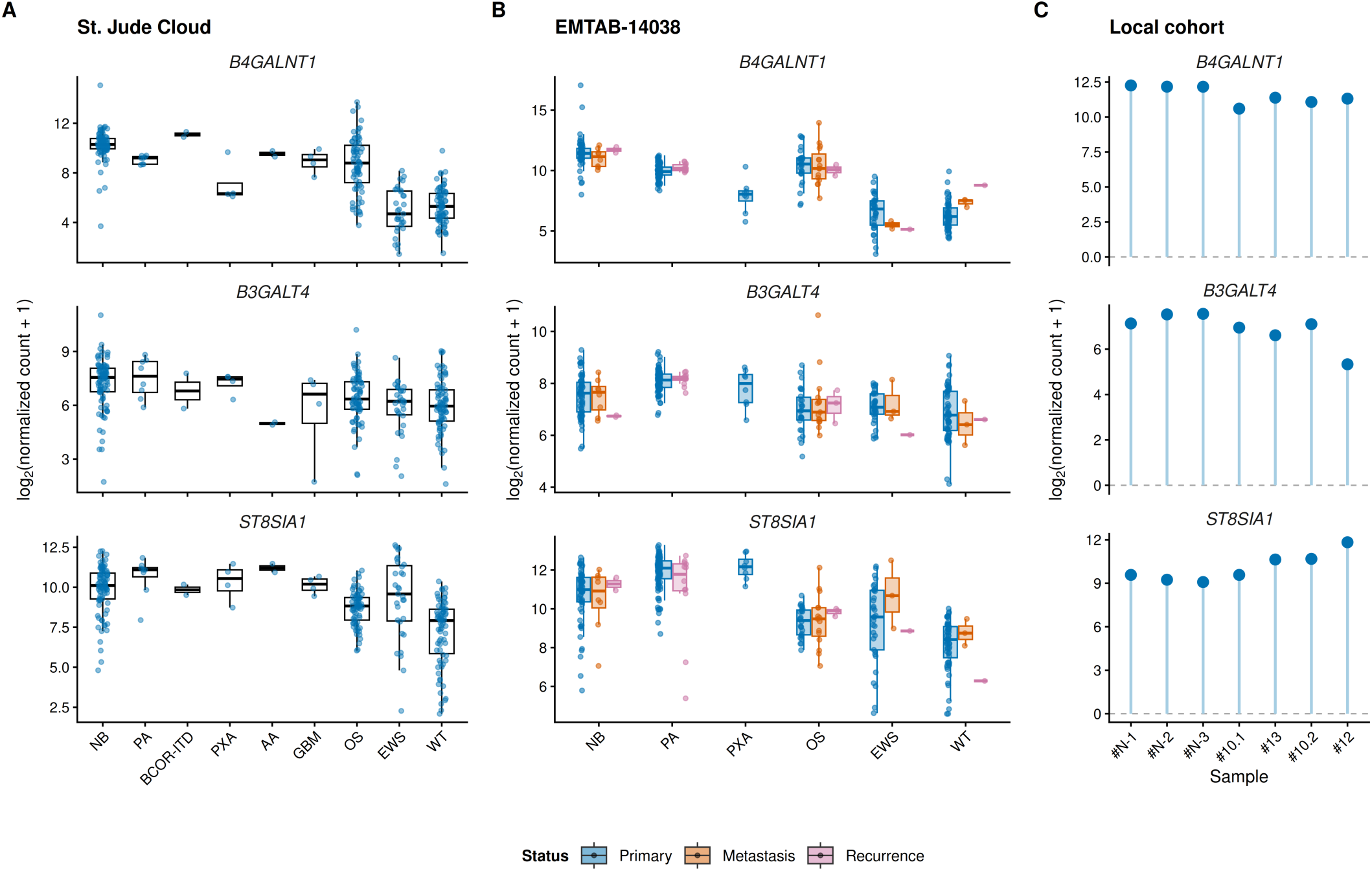
Expression of genes involved in GD2 biosynthesis and metabolism across pediatric tumor cohorts. Expression of *B4GALNT1*, *B3GALT4*, and *ST8SIA1* was analyzed in (A) the St. Jude Cloud cohort, (B) the E-MTAB-14038 cohort, and (C) seven samples from the local cohort. Gene expression is presented as log2(normalized count + 1). In (B), colors indicate disease status where available. Boxplots show the median and interquartile range, and individual points represent individual tumor samples. In (C), the dashed horizontal lines indicate the median expression of the respective gene across the seven samples. NB, neuroblastoma; PA, pilocytic astrocytoma; BCOR-ITD, CNS tumor with BCOR internal tandem duplication; PXA, pleomorphic xanthoastrocytoma; AA, anaplastic astrocytoma; GBM, glioblastoma; OS, osteosarcoma; EWS, Ewing sarcoma; WT, Wilms tumor.

In both the St. Jude Cloud and E-MTAB-14038 cohorts, expression of the three genes varied between tumor entities (Figure 6A,B). *B4GALNT1*, encoding the enzyme that catalyzes the formation of GM2 and GD2 from GM3 and GD3 (Figure 1), showed particularly pronounced entity-dependent differences. NB showed consistently high *B4GALNT1* expression, whereas lower expression was observed in PXA, EWS, and WT. OS showed a broader expression pattern with substantial variability and expression levels spanning from the range observed in EWS and WT to values comparable to those observed in neuroblastoma. *B3GALT4* expression also showed considerable inter-sample variability across tumor entities; however, median expression levels tended to be slightly higher in NB, PA, and PXA compared with the remaining entities. *ST8SIA1* was highly expressed in NB and several CNS tumor entities, whereas lower expression levels were observed particularly in OS, EWS, and WT. Similar entity-specific patterns were observed irrespective of disease status in the E-MTAB-14038 cohort.

Analysis of the local RNA-seq cohort further illustrated that the transcriptional configuration of the GD2 biosynthesis pathway differed between individual samples (Figure 6C). Most notably, sample #12 displayed the lowest *B3GALT4* expression and the highest *ST8SIA1* expression among the seven samples. Thus, expression of an individual biosynthetic enzyme alone did not consistently reflect the expected GD2 phenotype, suggesting that the combined activity of several pathway reactions needs to be considered.

We therefore applied the transcriptome-based GD2 score, previously published in Ustjanzew et al. (2025) [6], which integrates the expression of enzymes involved in ganglioside biosynthesis with the topology of the metabolic pathway (Figure 7). As the GD2 score represents the decision value of a linear SVM, values around zero indicate proximity to the separating hyperplane and should not be interpreted as a strict threshold for GD2 negativity. Rather, scores close to zero represent an indeterminate range in which GD2 expression may be low but not necessarily absent. The predicted GD2 scores showed a similar overall distribution in the two independent pan-cancer cohorts (Figure 7A,B). NB showed predominantly higher GD2 scores, whereas EWS and WT were characterized by lower scores. OS displayed substantial inter-sample heterogeneity, but included samples with high predicted GD2 scores in both datasets. CNS tumor entities in the St. Jude Cloud cohort were heterogeneous, with a particularly high predicted score in AA, whereas GBM and the two BCOR-ITD samples showed lower scores. Given the small sample numbers for these CNS subgroups (AA and CNS BCOR-ITD, n = 2 each; GBM, n = 4), these patterns should be interpreted descriptively and not as robust entity-specific differences.

**Figure 7.**
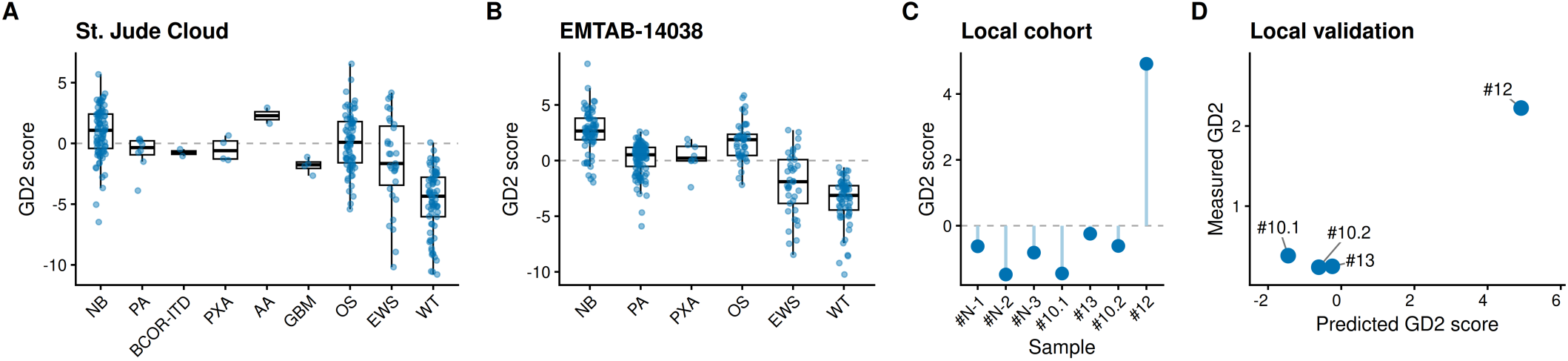
Transcriptome-based prediction of GD2 expression across pediatric tumor cohorts. Predicted GD2 scores were calculated from RNA-seq data using the transition-probability-adjusted Reaction Activity Score model implemented in GD2Viz. GD2 scores are shown for (A) the St. Jude Cloud cohort, (B) the E-MTAB-14038 cohort, and (C) the local RNA-seq cohort. Individual points represent individual samples; boxplots show the median and interquartile range. Dashed horizontal lines indicate a GD2 score of zero. (D) Association of predicted GD2 scores with GD2 abundance measured by mass spectrometry in the four local tumor samples for which both measurements were available. NB, neuroblastoma; PA, pilocytic astrocytoma; BCOR-ITD, CNS tumor with BCOR internal tandem duplication; PXA, pleomorphic xanthoastrocytoma; AA, anaplastic astrocytoma; GBM, glioblastoma; OS, osteosarcoma; EWS, Ewing sarcoma; WT, Wilms tumor.

Six of the seven samples, including all three normal tissue samples (#N-1, #N-2, and #N-3), had predicted GD2 scores close to or below zero (Figure 7C). Among the tumor samples, this included the paired CNS HGNET-BCOR samples obtained at primary disease (#10.1) and metastatic relapse (#10.2), as well as the relapsed GBM (#13). In contrast, sample #12, a supratentorial AA obtained at primary disease, showed a markedly higher predicted GD2 score than all other samples and also exhibited the highest GD2 abundance measured by MS (Figure 7D). The concordance between predicted and measured GD2 was particularly evident in sample #12 and was consistent with its transcriptional pathway configuration. This sample showed the highest *ST8SIA1* and the lowest *B3GALT4* expression among the seven samples, a pattern compatible with increased flux into the b-series through GD3 while limiting the downstream conversion of GD2 to GD1b.

Together, our analyses indicate that GD2 abundance is reflected in the transcriptional organization of the GG biosynthesis pathway and may depend on the coordinated expression of multiple pathway enzymes, rather than on a single gene. The particularly high predicted and measured GD2 abundance in sample #12, together with its distinct expression pattern of *ST8SIA1* and *B3GALT4*, exemplifies this relationship.

### 3.7. High GD2 expression is positively associated with B4GALNT1 expression and negatively associated with B3GALT4 expression

To further investigate the relationship between ganglioside biosynthetic gene expression and GD2 abundance, we next quantified *B4GALNT1*, *ST8SIA1*, and *B3GALT4* by qRT-PCR in local tumor samples with available MS GD2 measurements. In nine brain tumors, we observed a significant positive association between *B4GALNT1* expression and GD2 abundance (r = 0.810, 95% CI 0.315 to 0.958, p = 0.0082), indicating that higher values of one variable were associated with higher values of the other (Figure 8A, left panel). In contrast, only a moderate positive but non-significant association was observed between GD2 and *ST8SIA1* expression (r = 0.428, 95% CI -0.330 to 0.850, p = 0.2505) (Figure 8A, middle panel). Indeed, several samples expressed high *ST8SIA1* but not high GD2. Moreover, high GD2 abundance in brain tumors may also result from reduced downstream conversion to more complex gangliosides, potentially due to a reduction in the expression of *B3GALT4*, which encodes for the enzyme required to transform GD2 into GD1b. Pearson correlation analysis showed indeed a significant negative correlation between the two variables (r = -0.687, 95% CI -0.928 to -0.0426, p = 0.0408) (Figure 8A, right panel). The AA sample (#12) with the highest GD2 expression showed the highest *B4GALNT1* expression and the lowest *B3GALT4* expression, supporting the hypothesis that combined expression of different genes is required to understand and predict GD2 expression. In OS, based on qRT-PCR data, the expression of *B4GALNT1* was significantly lower than in NB and brain tumors (Figure 8B) and OS samples with the highest GD2 amount in flow cytometry also had the highest *B4GALNT1* expression (Figure 8C), even if the number of samples was too low to calculate a correlation. Overall, the experimental data support an association between GD2 abundance and the expression of enzymes involved in its synthesis and downstream metabolism, particularly *B4GALNT1* and *B3GALT4*.

**Figure 8.**
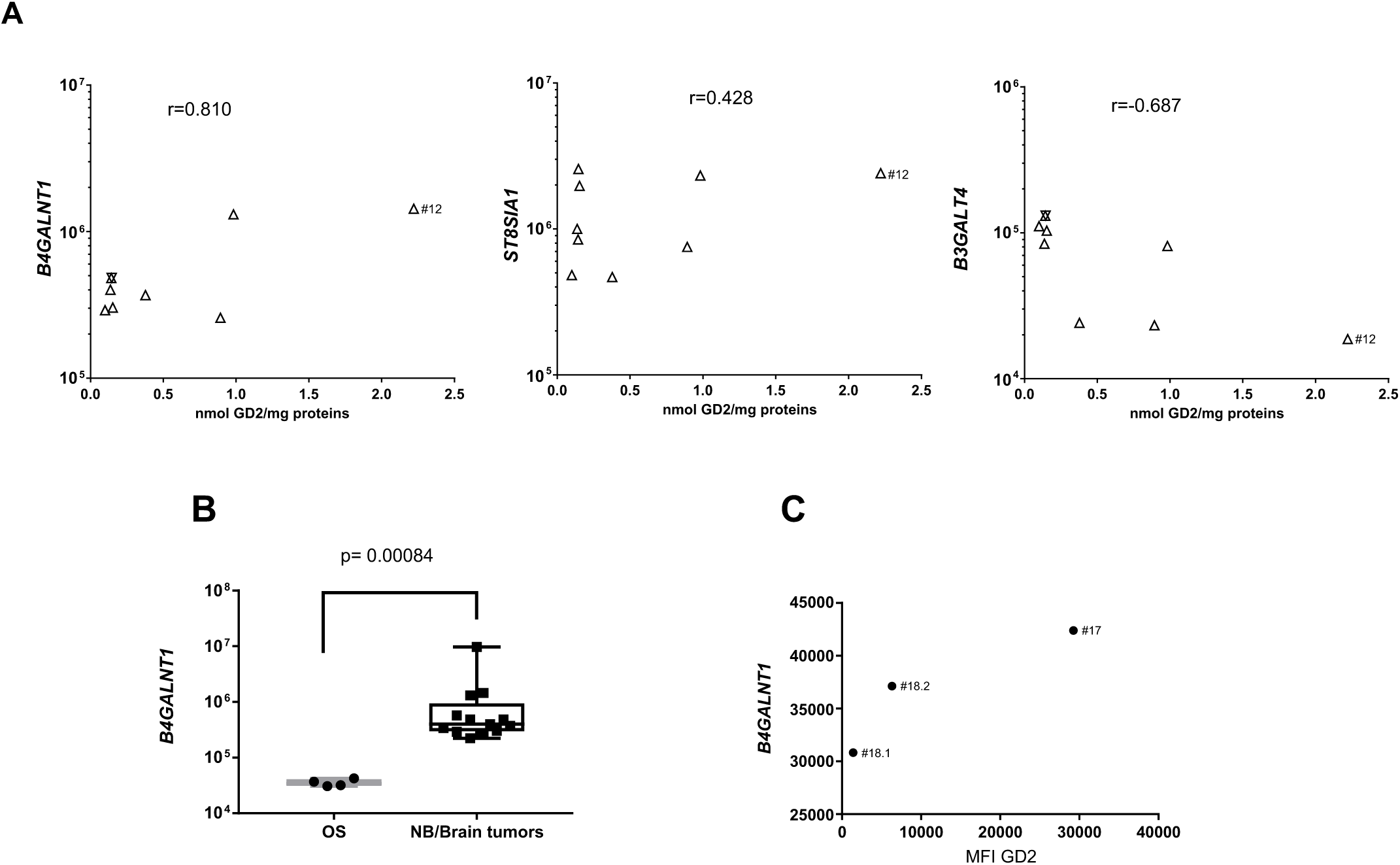
*B4GALNT1* is associated with high GD2 expression. The expression of the indicated genes (Y-axis) was analyzed by qRT-PCR. (A) The expression was analyzed in brain tumors and compared to the amount of GD2 measured by mass spectrometry (nmolGD2/mg proteins) in the same samples. (B) *B4GALNT1* expression was analyzed in osteosarcoma (OS), neuroblastoma (NB), and brain tumor samples. (C) *B4GALNT1* expression was compared to the MFI of GD2 in OS. The ID of the samples from Supplemental Table 1 is shown. Statistical significance was assessed using Pearson correlation for analysis in A and the Mann-Whitney U test for analysis in B.

## 3. Discussion

GD2 is an important molecular target for cancer therapy. Currently, 55 clinical studies are looking for participants for anti-GD2-directed therapies, including 44 studies enrolling pediatric patients (based on clinicaltrials.gov, accessed on 15.09.2026). Analysis of the broader GG profile is essential to understand why GD2 is produced in only certain tumor entities, which biomarkers predict its expression, and how to induce GD2 in heterogeneously expressing tumors.

Our MS quantification reveals that among the analyzed tumor entities, only CNS tumors exhibit high GD2 concentrations comparable to those found in NB. Within the CNS category, GD2 expression has been extensively investigated in GBM due to the critical need for novel therapeutic targets in this aggressive disease. Consistent with historical flow cytometry data from patient samples, GD2 is universally expressed across all analyzed GBM specimens, with certain samples displaying exceptionally high levels [8]. Furthermore, high-performance liquid chromatography analyses in the literature confirm GD2 expression across various grades of astrocytoma. Consequently, the distinct GG composition of brain tumors has been repeatedly proposed as a valuable biomarker to improve patient stratification [9] [7,10]. This pattern is consistent with the close relationship between GG metabolism and neuronal or neuroectodermal differentiation. GG are highly abundant in the nervous system, where they contribute to membrane organization, cell–cell interactions, signal transduction, and neuronal development. In adult neural tissues, GG biosynthesis is directed toward the generation of complex GG, with GD2 representing an intermediate within this pathway, while in embryonal tumors the synthesis of GG is stopped at simple GG, including GD3 and GM3 [11]. Thus, elevated GD2 levels in CNS tumors may not solely indicate a tumor-specific aberration, but may also reflect lineage-associated GG metabolism.

In contrast, our MS analysis indicates that GG biosynthesis in three extracranial tumors (OS, EWS, and WT) is largely restricted to the simple GGs GM3 and GD3. This aligns with the non-neuronal origin of these malignancies, which exhibited low GD2 expression and barely detectable levels of complex GGs, particularly GT1b. By comparison, we detected complex GG in almost all brain tumor samples. This distribution reflects physiological tissue differences: in mammals, GM3 is the predominant GG in organs such as the lung, liver, stomach, intestine, and kidney, where it accounts for more than 50% of total GG. In the brain, however, GM3 represents only a minor fraction, whereas more complex GG, including GM1, GD1a, GD1b, and GT1b, predominate [12,13]. Several publications have reported GD2 expression in non-CNS pediatric tumors, particularly EWS [14–17]. However, the results have not always been consistent, partly because different methods have been used to detect GD2 expression. Several studies have assessed GD2 by immunohistochemical staining of paraffin-embedded tissues. This approach is not expected to generate fully reproducible results, because GG are soluble in the solvents used during paraffin processing and slide preparation [18]. Staining of fresh-frozen tissues with an anti-GD2 antibody is more reliable and has also demonstrated GD2 expression in the majority of EWS samples [16]. However, immunohistochemistry is a semi-quantitative method with a limited linear dynamic range and cannot reliably distinguish among high levels of antigen expression. Flow cytometry may help to better discriminate levels of GD2 expression. Using flow cytometry, GD2-high NB samples have been shown to express clearly higher levels of GD2 than EWS cell lines or patient samples [16]. Antibody-based GD2 detection is further complicated by cross-reactivity. The widely used 14G2a clone cross-reacts with a non-glycan protein epitope. While this specific target remains debated, anti-GD2 antibodies consistently bind proteins in Western blots, meaning cross-reactivity via molecular mimicry remains an unresolved issue [19] [20] [21] [22]. In OS, GD2 expression has been demonstrated in virtually all samples by staining on FFPE tissues [23]. However, the combination of dinutuximab with GM-CSF did not significantly improve disease control rate in recurrent OS [24], and no objective response to CAR-T cells against GD2 was observed in a recent study in a small cohort of eleven patients [25]. If flow cytometry of patient samples is used, GD2 expression is heterogeneous, and the expression is lower than in brain tumors [5]. Combining flow cytometry and MS analysis, our data suggest a very variable and heterogeneous expression of GD2 within and between OS samples. In WT, GD2 is not considered as a relevant target, and our results confirm previous results obtained with staining of unprocessed tumor tissue samples [26], [27].

In the therapeutic setting, the level of GD2 expression required to achieve a response to anti-GD2 treatment remains undefined, and is likely to vary according to the therapeutic modality. Thus far, the clinical benefit of anti-GD2 monoclonal antibodies has been demonstrated most clearly in NB, which represents the tumor entity with the highest GD2 expression. In contrast, alternative therapeutic formats, including CAR-T cells, may be capable of recognizing lower antigen densities and have shown encouraging results in H3K27M-mutant diffuse intrinsic pontine glioma/diffuse midline glioma [28]. Our findings highlight that GD2 expression is intrinsically heterogeneous within tumor samples, a feature more effectively captured by flow cytometry than by bulk MS. Heterogeneity in GD2 expression has been associated to the grade of differentiation of the tumors. When frozen osteosarcoma (OS) tissues were stained with an anti-GD2 monoclonal antibody, labeling was restricted to undifferentiated cellular areas [18]. This heterogeneity may have important therapeutic implications. GD2 has been reported to be preferentially expressed by cancer stem cell populations, which typically represent only a small fraction of the tumor but are thought to drive tumor initiation, metastasis, therapeutic resistance, and disease relapse [29,30]. Consequently, tumors with relatively low overall GD2 abundance may still harbor a biologically and clinically relevant GD2-positive subpopulation. Targeting these cells could provide an additional therapeutic benefit also in GD2-low-expressing tumor entities, particularly in the context of combined chemo-immunotherapeutic strategies aimed at eliminating both the bulk tumor population and potentially treatment-resistant GD2-positive subpopulations. This concept is supported by clinical evidence from NB, where combining chemotherapy with anti-GD2 antibodies has demonstrated enhanced antitumor activity. In a retrospective study of patients with relapsed or refractory NB, chemo-immunotherapy with dinutuximab beta achieved an objective response rate of 64%, including 71% among patients previously exposed to dinutuximab beta. Notably, responses were also observed in two patients who had experienced disease progression during prior dinutuximab beta treatment [31]. Furthermore, the randomized BEACON Immuno trial demonstrated higher response rates and a favorable progression-free survival signal with the addition of dinutuximab beta to chemotherapy compared with chemotherapy alone [32]. Importantly, this therapeutic concept is now being investigated beyond NB in the ongoing international phase I CESS-GD2 trial (NCT06839703), which evaluates the safety, tolerability, and preliminary antitumor activity of dinutuximab beta in combination with conventional VDC/IE chemotherapy in patients with GD2-positive EWS.

Our results highlight the utility of analyzing the expression of enzymes involved in GG synthesis, particularly *B4GALNT1*, to predict GD2 expression [11]. During brain development, *B4GALNT1* is upregulated and drives the transition from simple to complex GG synthesis [11]. Consistent with this, our findings show that *B4GALNT1* expression is especially high in NB and CNS tumors. Furthermore, GD2 expression correlated positively with *B4GALNT1* expression in CNS tumors, and OS samples with high GD2 MFI also exhibited elevated *B4GALNT1* levels. Because in non-CNS tumors analyzed in this work the synthesis of the GG was stopped at GM3 and GD3, regulation of *ST8SIA1* and/or *B4GALNT1* is necessary to induce high GD2 expression. Several experimental models have indeed shown that induction of these two enzymes can increase GD2 expression. Inhibitors of the Enhancer of zeste homolog 2 (EZH2), like tazemetostat, have been used to upregulate GD2 expression in several tumor types including NB [33], OS [34], EWS [35] and medulloblastoma [36]. However, it should be noted that the effect appears to be cell-specific, as the treatment did not result in an increase in GD2 concentration in certain OS cell lines [37]. EZH2 inhibition can induce the expression of *ST8SIA1* and only at a lower level of *B4GALNT1* [33], [35]. Thus, the efficacy of the treatment may depend on the availability of the respective precursors in the original tumors, leading to a heterogeneous response between patients. Notably, *B4GALNT1* is located on chromosome 12q (12q13.3), as *MDM2* (12q15) and *CDK4* (12q14.1). Amplification of 12q13–15 is a hallmark of dedifferentiated liposarcoma and has been described at lower frequency in several human neoplasms, including 8-10% of GBM and AA [38], 2% of NB [39], and 10% of high grade OS (but 67% of parosteal low-grade OS) [40]. In NB, amplification of chromosome 12 has been associated with aggressive clinical behavior [39]. In OS, *MDM2* amplification has been associated with tumor progression and metastasis [41]. Co-amplification of *CDK4* and *MDM2* is found in 79% of high-grade OS, and the region carrying *B4GALNT1* is co-amplified with *CDK4* in most of the tumors [40]. Co-amplifications of *B4GALNT1* with *MDM2* have also been described in dedifferentiated liposarcoma [40]. In NB, *B4GALNT1* was shown to be overexpressed in the 12q-amplified group [39]. Thus, amplification of *B4GALNT1*, or amplification of *CDK4* and *MDM2*, which are already part of standard routine pathology assessment in sarcoma, may be useful for identifying samples with high GD2 expression. These markers could therefore help guide the selection of cases for further GD2 quantification and should be investigated in larger cohorts to confirm their diagnostic and potential clinical utility.

In contrast to non-CNS tumors, where GD2 expression is more likely to reflect pathological activation of GG biosynthesis toward more complex GG, GD2 accumulation in CNS tumors may also result from reduced expression of downstream genes required for the conversion of GD2 into more complex GG. We detected indeed in CNS tumors a negative correlation between the gene required to transform GD2 into the more complex GG GD1b (*B3GALT4*) and the amount of GD2, a correlation that has been previously described also in NB [42]. These results support our hypothesis that combined expression of different genes, involved in GD2-promoting and -mitigating reactions, is required to understand and predict GD2 expression [6]. Consistent with our experimental findings, our transcriptome-based GD2 score, which integrates ganglioside biosynthesis enzyme expression with metabolic pathway topology, predicted predominantly higher scores in NB samples and lower scores in EWS and WT. OS displayed substantial inter-sample heterogeneity, although several samples exhibited high predicted scores. Furthermore, the model successfully identified the CNS tumor with the highest measured GD2 expression.

In conclusion, although cellular lineage and differentiation state may influence GD2 expression, molecular alterations such as *B4GALNT1* overexpression can also drive high GD2 levels, particularly because its precursor GD3 was detected in most non-CNS tumors analyzed here. MS provides a robust method for quantifying GD2 in tissue samples; however, the presence of non-tumor cell populations, including immune and stromal cells, may dilute the tumor-associated signal and result in lower apparent GD2 concentrations. Flow cytometry is therefore a valuable complementary approach, as it enables cell type-specific assessment of GD2 surface expression. Importantly, a transcriptome-based GD2 score could serve as a screening tool to select patients with high GD2 levels for subsequent direct validation. Our findings therefore suggest that complementing bulk quantitative approaches such as MS with single-cell techniques, including flow cytometry, provides a more comprehensive assessment of GD2 expression and may improve the identification of patients most likely to benefit from GD2-targeted immunotherapies.

## Supplementary Materials

Figure S1: Thin-layer chromatography analysis of Osteosarcoma samples; Table S1: Characteristics of the patients and the samples.

## Author Contributions

**Conceptualization**, C.P.; A.W.; A.U.; R.S.; J.F. **methodology**, A.U.; **software**, A.U.; F.M.; R.S. **validation**, C.P., A.U.; F.M. **investigation**, C.P.; A.W.; A.U.; F.M.; K.B.; X.M.; S.K.; S.W.; L.S.; R.S.; **resources**, A.W.; A.U.; K.EM.; F.M.; D.A.; L.S.; A.R. **data curation**, C.P.; A.U.; R.S**. writing—original draft preparation**, C.P. A.U.; A.W.; R.S.; **writing—review and editing**, C.P.; A.W.; A.U.; K.EM.; F.M.; A.R.; D.A.; K.B.; X.M.; S.K.; S.W.; L.S.; R.S.; J.F..; **visualization**, C.P.; A.U.; S.W.; R.S. **supervision**, C.P.; R.S; J.F. **project administration**, C.P.; J.F.; **funding acquisition**, J.F.; F.M. All authors have read and agreed to the published version of the manuscript.”.

## Institutional Review Board Statement

This study was performed in agreement with the Declaration of Helsinki regarding the use of human material for re-search. Ethical approval was obtained from the local ethics committee: No. 837.211.17 (11045), 21 November 2017; No. 2020-15404, 16 November 2020; No. 2021-15871, 19 May 2021.

## Informed Consent Statement

In accordance with the ethics committee of Rhineland–Palatinate, written informed consent was obtained from all patients or their custodians for scientific use of surplus tissue not required for histopathological diagnosis.

## Data Availability Statement

The following St. Jude Cloud data sets were used: Pediatric Cancer Genome Project (PCGP) and Childhood Solid Tumor Network (CSTN): This study used data generated by the St. Jude Children’s Research Hospital—Washington University Pediatric Cancer Genome Project and Childhood Solid Tumor Network [49]. Genomes for Kids (G4K): This study used data generated by the St. Jude Children’s Research Hospital Genomes for Kids Study [50]. Real–Time Clinical Genomics (RTCG): This study makes use of data generated by St. Jude Children’s Research Hospital [51].

## Acknowledgments

This publication contains data from the medical dissertation of S.K and K.B.

## Abbreviations

The following abbreviations are used in this manuscript:

MS: Mass spectrometry
NB: Neuroblastoma
OS: Osteosarcoma
WT: Wilms tumor
MFI: Median fluorescence intensity
PA: Pilocytic astrocytoma
EWS: Ewing sarcoma
PXA: Pleomorphic xanthoastrocytoma
AA: Anaplastic astrocytoma
BCOR-ITD: CNS tumor with BCOR internal tandem duplication
NB: Neuroblastoma
GG: Gangliosides

