## Supplemental data for "High GD2-Expressing Pediatric Tumor Subtypes and Their Surrogate Markers Identified Through Multi-Assay Ganglioside Analysis"

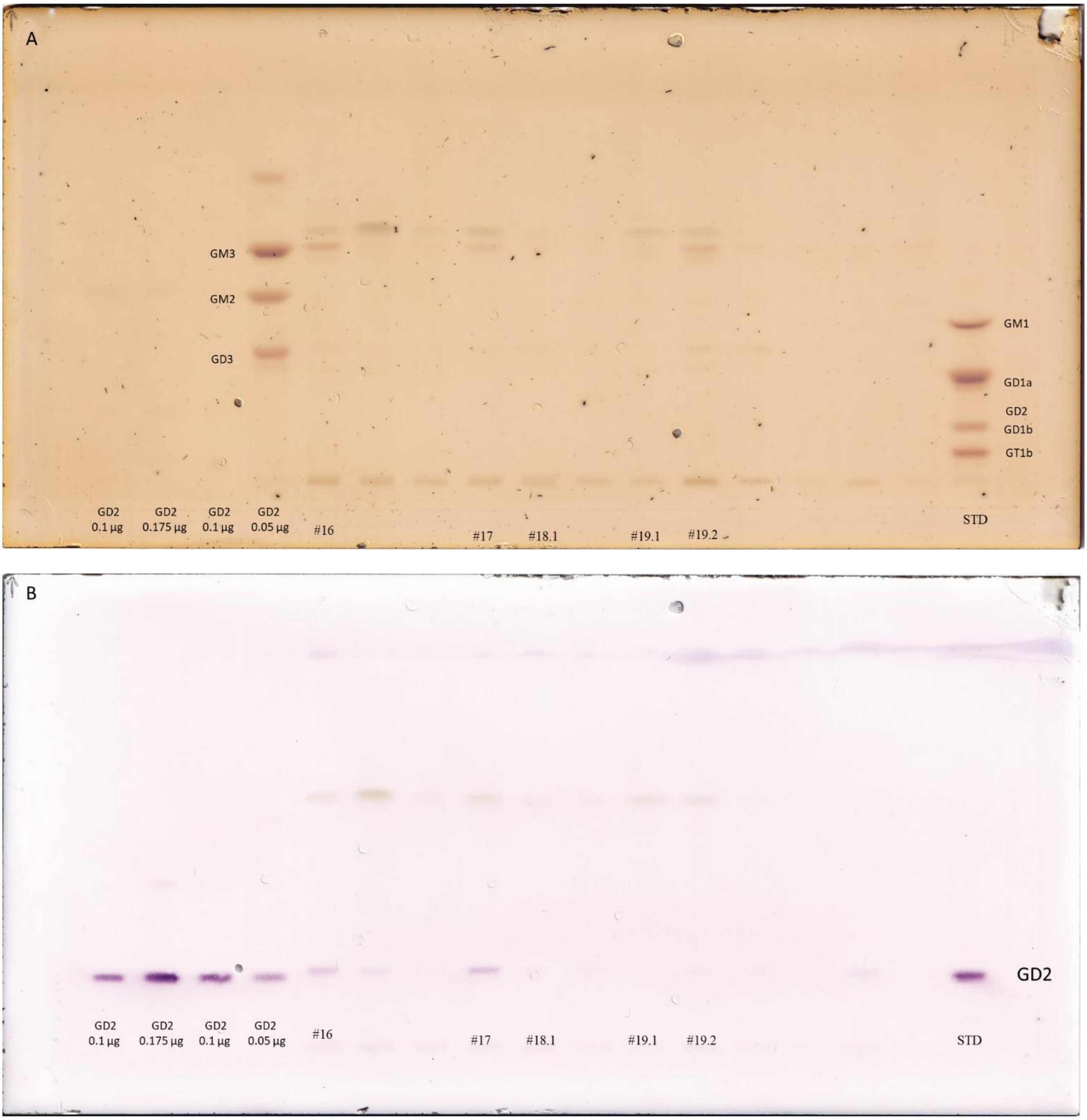


**Supplemental Figure 1. Thin layer chromatography analysis of Osteosarcoma samples**. Lipids were separated and the slide was stained with orcinol (A) or with an anti-GD2 antibody (B). Purified GD2 at different concentrations was used as positive control. STD indicates ganglioside standards

| ID | Age | Sex | Tumor entity | Sample localization | Disease status | GD2 (nmol/mg proteins) | GD2 (MFI) |
|---|---|---|---|---|---|---|---|
| #1 | 12 y | f | PA | Infratentorial | PD | 0.071 | |
| #2 | 6 y | m | PA | Infratentorial | PD | 0.982 | |
| #3 | 13 y | m | PA | Infratentorial | PD | 0.132 | |
| #4 | 15 y | f | PA | Pinealis | PD | 0.402 | |
| #5 | 11 y | f | PA | Infratentorial | PD | 0.146 | |
| #6 | 13 y | f | PA | Infratentorial | PD | 0.143 | |
| #7 | 8 y | m | PA | Infratentorial | PD | 0.137 | |
| #8 | 3 y | f | PA | Infratentorial | PD | 0.153 | |
| #9 | 6 y | m | AA/PA | Supratentorial | PD | 0.1 | |
| #10.1 | 5 y | m | BCOR-ITD | Supratentorial | PD | 0.382 | |
| #10.2 | 6 y | m | BCOR-ITD | Extracranial metastasis | MR | 0.238 | 24957 |
| #11 | 13 y | f | PXA | Supratentorial | PD | 0.184 | |
| #12 | 10 y | f | AA | Supratentorial | PD | 2.224 | |
| #13 | 10 y | f | GBM | Supratentorial | R | 0.249 | 9745 |
| #14 | 24 y | f | GBM | Supratentorial | R | 0.378 | |
| #15 | 45 y | f | GBM | Supratentorial | R | 0.893 | |
| #16 | 13 y | m | OS | Primary tumor (Femur), teleangioectatic | PD | 0.02 | |
| #17 | 13 y | m | OS | Primary tumor (femur, biopsy) | PD | 0.066 | 29263 |
| #18.1 | 18 y | m | OS | Metastasis (lung) | Second MR | 0.01 | 1405 |
| #18.2 | 19 y | m | OS | Metastasis (lung) | Fourth MR | 0.015 | 6321 |
| #19.1 | 13 y | f | OS | Primary tumor (humerus) | PD | 0 | |
| #19.2 | 15 y | f | OS | Metastasis (lung) | Third R | 0.012 | |
| #20 | 16 y | m | OS | Primary tumor (os ileum) | PD | 0.026 | |
| #21 | 20 y | m | OS | Primary tumor (femur, amputation) | First MR | n.a. | 18868 |
| #22.1 | 4 y | f | EWS | Primary tumor (rib) | PD | 0.001 | |
| #22.2 | 5 y | f | EWS | Primary tumor | PD | 0.006 | 4031 |
| #22.3 | 6 y | f | EWS | Metastasis (intracranial) | Second R | 0.011 | 4989 |
| #23 | 10 y | m | EWS | Primary tumor (lumbar spine) | PD | 0.036 | |
| #24 | 1 y | M | WT | Left kidney and bilateral nephroblastomasis | PD | 0.01 | |
| #25 | 12 y | F | WT | Right kidney | PD | 0.04 | |
| #26 | 0 y | f | WT | Right kidney | PD | 0.006 | |
| #27.1 | 8 y | f | WT | Right kidney | PD | 0 | |
| #27.2 | 10 y | f | WT | Metastasis (thoracic soft tissue) | Second MR | 0.023 | |
| #28 | 7 y | m | WT | Right kidney | PD | 0.002 | 1778 |
| #29 | 4 y | f | WT | Right kidney | PD | 0.006 | 2189 |
| #30 | 5 y | f | WT | Left Kidney | PD | 0.002 | |
| #31 | 1 y | f | NB | Intraspinal, extradural T12 – L2 | PD | 2.65 | |
| #32 | 0 y | m | NB | Left adrenal gland | PD | 2.53 | |
| #33 | 0 y | f | NB | Right adrenal gland | PD | 1.24 | 35725 |
| #34 | 9 y | m | NB | Paravertbral, retroperitoneal | PD | 1.74 | |

**Supplemental Table 1. Characteristics of the patients and the samples.** Tumor entities**:** NB, neuroblastoma; PA, pilocytic astrocytoma; BCOR-ITD, CNS tumor with BCOR internal tandem duplication; PXA, pleomorphic xanthoastrocytoma; AA, anaplastic astrocytoma; GBM, glioblastoma; OS, osteosarcoma; EWS, Ewing sarcoma; WT, Wilms tumor. Disease status: PD, primary disease: MR: metastatic relapse: R, relapse. Age and disease status are at sample collection. The amount of GD2 measured by mass spectrometry (nmol/mg proteins) and by flow cytometry (MFI) is indicated. Patient identifiers (ID) are indicated by the integer, while decimals represent individual samples from the same patient
